# Prebiotic substrate prioritization in *Segatella copri*, a therapeutic target for gut microbiome repair in undernourished Bangladeshi children

**DOI:** 10.64898/2026.12.23.776195

**Authors:** Emma Kiehn, Matthew C. Hibberd, Suzanne Henrissat, Ye Chen, Jesper Holck, Lara Pfaff, Dmitry A. Rodionov, Michael J. Barratt, Anne S. Meyer, Bernard Henrissat, Jeffrey I. Gordon

## Abstract

*Segatella copri* is a target of a recently developed microbiota-directed complementary food formulation (MDCF-2) that, in randomized controlled clinical trials of 12-18-month-old Bangladeshi children with moderate acute malnutrition, produced significantly better ponderal and linear growth than a calorically less dense, commonly employed ready-to-use supplementary food. *S. copri* strains harbor polysaccharide utilization loci (PULs) encoding carbohydrate-active enzymes (CAZymes) that enable the breakdown of complex carbohydrates. *S. copri* BgF5_2 is an isolate with high genomic similarity to *S. copri* strains (metagenome-assembled genomes, MAGs) whose abundances correlate positively with ponderal growth responses to MDCF-2 and whose PUL responses were used to identify bioactive glycan structures in MDCF-2. These findings provided a rationale for examining the effects of different glycans on the growth and expression of CAZymes in this strain. Here, we examine the effects of various MDCF-2-related pectic poly- and oligosaccharides and hemicellulosic structural elements, on growth and transcriptional responses of *S. copri* BgF5_2 PULs and their associated CAZymes. Comparative analyses of PUL gene composition and expression plus transcription factor (TF) regulons support a model where CAZymes from different PULs plus non-PUL associated CAZymes, carbohydrate transporters and intracellular catabolic enzymes coordinate degradation of various pectin structures (including methylated homogalacturonan and xylogalacturonan) in *S. copri*. These findings enhance our understanding of carbohydrate structures that selectively activate PULs in *S. copri* and provide insights that should help guide design of pectin-containing prebiotics targeting the microbiomes of children with undernutrition.

**Significance:** The abundances of specific strains of *Segatella copri* encoding discrete collections of polysaccharide utilization loci positively correlate anthropometric recovery in undernourished Bangladeshi children treated with a microbiota-directed therapeutic food supplement. Pectins are complex polysaccharides that represent one of the most structurally diverse glycan families in the human diet and comprise a component of a microbiota-directed therapeutic food for treating undernourished chlidren. This study characterizes enzymatic and regulatory factors that affect the ability of one such *S. copri* strain to metabolize components of pectins. As such, it illustrates the need to decipher how molecular components of therapeutic foods are metabolized by their growth-promoting microbial targets in order to design of microbiota-targeted food formulations that are culturally acceptable, affordable and scalable for different populations.

## INTRODUCTION

Recent efforts have focused on the design, preclinical and clinical evaluation of Microbiota-Directed Complementary Foods (MDCFs) that repair perturbations in postnatal gut microbial community assembly/maturation observed in children with moderate or severe forms of acute malnutrition (*1, 2*). MDCFs tested to date are rich in complex, non-cereal, pectinaceous and hemicellulosic polysaccharides. One formulation (MDCF-2) has been shown in randomized controlled trials to produce superior ponderal and linear growth responses in 12-18 month-old Bangladeshi children with moderate acute malnutrition (MAM) compared to a commonly employed, calorically less dense, ready-to-use supplementary food (RUSF) (*3, 4*).

Identifying the bioactive components of MDCFs and their targets in the microbiota presents an opportunity to decipher the connections between food and healthy growth of children (*5*). Analyses of serially collected fecal samples from participants in these clinical trials have identified bacterial strains whose abundances were positively associated with growth responses (*3, 6*). The genomes of these strains and their encoded metabolic machinery were characterized by shotgun sequencing of fecal DNA and generating ‘metagenome-assembled genomes’ (MAGs). One such positively growth-associated taxon, *Segatella copri*, is a member of the bacterial phylum Bacteroidota and harbors polysaccharide utilization loci (PULs). PULs typically encode surface glycan-binding proteins (SGBPs) and transporters, most notably TonB-dependent transporter (SusC/D) orthologs, and carbohydrate-active enzymes (CAZymes) that cleave the bonds between structural elements of specific polysaccharides (*7*). Expression of PULs are controlled by their associated transcriptional factors, typically extracytoplasmic function sigma/anti-sigma factor pairs, hybrid two-component systems (HTCS), or one-component systems (SusR) that share a periplasmic oligosaccharide-sensing domain but differ in structure of their cytoplasmic domains. Together, PUL components in members of Bacteroidota allow detection, uptake and degradation of different types of complex carbohydrates that are otherwise not digestable because our human genomes do not encode the requisite CAZymes (*7–10*).

*In vitro* transcriptional profiling of the *S. copri* type strain DSM 18205 during exposure to dietary plant polysaccharides has defined PULs and stand-alone catabolic genes that are upregulated during growth on arabinan, pectic galactan, inulin, mixed-linkage β-glucan, pectins, including homogalacturonan (HG) and rhamnogalacturonan I (RGI), as well as xylan and xyloglucan (*11*). Growth kinetics and the time course of expression of individual SusC/D genes in medium supplemented with a mixture of these glycans revealed rapid derepression of target genes, suggesting the involvement of substrate-specific regulatory mechanisms for glycan sensing and transcriptional responses (*11*). Regulatory mechanisms for four PULs targeting arabinan, galactan, inulin and arabinoxylan, have been studied in detail in *S. copri* strains DSM 18205 and HDD04 using genetic inactivation and complementation of corresponding HTCS genes; the results confirmed the essential role of these PULs for utilization of each glycan (*12*).

PULs have proved useful in predicting the growth capabilities of different Bacteroidota species as well as the capacity of different strains of a given species to utilize distinct sets of glycans (*12–15*). In principle, given the considerable strain-level diversity that exists within and between human gut communities, characterizing PUL repertoires in MAGs and their cultured representatives can provide insights about the generalizability of the efficacy of MDCFs in individuals representing different cultural/geographic, age and health conditions. For example, in one RCT analysis, only 2 of 11 *S. copri* MAGs (Bg0018 and Bg0019) displayed abundances that were significantly positively associated with ponderal growth (change in weight-for-length *Z* score, WLZ; (*6*)). Ten conserved PULs were identified between the genomes of these two MAGs, which are predicted to metabolize glycans including β-glucan, β-mannan, xylan, pectin/pectic galactan, and arabinogalactan. A strain of *S. copri* (Bg F5_2) was cultured from the fecal microbiota of an MDCF-treated Bangladeshi child; its 22 PUL repertoire included 9 of these 10 conserved PULs. A recent study used a CAZyme-based search strategy to evaluate additional food staples, commonly consumed in LMICs where the burden of undernutrition is high, as candidate MDCF ingredients based on their ability to supply bioactive glycans at higher levels than in the staples used to formulate the current version of MDCF or in additional active forms (*16*). This study highlighted the potential of sweet potato, specifically its pectinaceous glycan components, to target growth-associated members of the microbiota of undernourished children, specifically *S. copri*, and to directly or indirectly suppress the levels of enteropathogens such *Camplyobacter jejuni* and *Clostridium perfriengens*.

The present study examines how pectinaceous glycans are prioritized and utilized by *S. copri* strain BgF5_2. Responses to individual structural components of pectins as well as to mixtures were assessed using *in vitro* growth assays, profiling transcription of components of its carbohydrate utilization apparatus as well as enzyme assays. The approach described can be used to select foods and identify prebiotic glycans that support the fitness and expressed beneficial functions of this saccharolytic therapeutic target.

## RESULTS

### Predicted substrate specificities of pectin-targeting PULs in *S. copri* BgF5_2

A semi-automated process for identifying CAZymes and using their syntenic relationships to the PUL signature genes SusC and SusD was previously employed to define the PUL repertoire of *S. copri* BgF5_2 (*5, 6*). To identify candidate pectin-degrading PULs, we searched the predicted PUL repertoire of this isolate for CAZymes assigned to families GH28 (polygalacturonase), GH105 (unsaturated rhamnogalacturonyl hydrolase), GH43 (β-xylosidase / arabinofuranosidase / galactanase), GH2 (β-galactosidase / β-glucuronidase), GH53 (endo-β-1,4-galactanase) and polysaccharide lyase family PL1 (pectate lyase / pectin lyase; see Methods). These searches implicated PUL 2, PUL 9, PUL 16, and possibly PUL 20 and PUL 21, which also encode CAZymes predicted to process α-glucan substrates (e.g. starch, pullulan or glycogen), namely GH13, GH97, GH77, GH133, GH57, and GT4 (**Figure 1A, Supplementary Figure 1A, Supplementary Table 1**). The genomic structure and predicted activities of the CAZymes comprising PUL 2 suggested that this PUL is composed of at least two distinct genomic units that are predicted to target arabinan (including arabinose substitutions of pectin) and α-glucan substrates, respectively (PUL2a in **Figure 1A** and PUL2b in **Supplementary Figure 1A**). The enzymes encoded by genes in PUL 9 display predicted substrate specificity for pectin and pectic galactan, including the CAZyme families PL1 (locus tag BBPDHENA_01151), GH53 (01152), and GH2_1 (01153). PUL 16 encodes a unique CAZyme (01739) that harbors two catalytic domains from families GH28 and GH105 (referred to as GH28|GH105 hereafter), in which both modules are predicted to encode pectin-relevant enzyme activities. Furthermore, this PUL contains a gene (01736) with distant similarity to esterases from family CE8, whose members generally display pectin methylesterase activity (see *Methods*; **Supplementary Table 1**). Similar to PUL 2b, PUL 16 also encodes a cluster of α-glucan processing enzymes (GH13, GH97, GH77). PUL 21 encodes enzymes predicted to be involved in host mucin processing, including CAZyme families GH20 and GH29 as well as a number of sulfatases that may contribute to sulfated mucin degradation. The ability to degrade sulfated arabinogalactan proteins from plant polysaccharides has been proposed to provide a competitive advantage to certain human gut *Bacteroides* species, such as *Bacteroides plebeius*, but this degradation pathway is commonly thought to contribute to consumption of host-derived glycans (*17*).

**Fig. 1:**
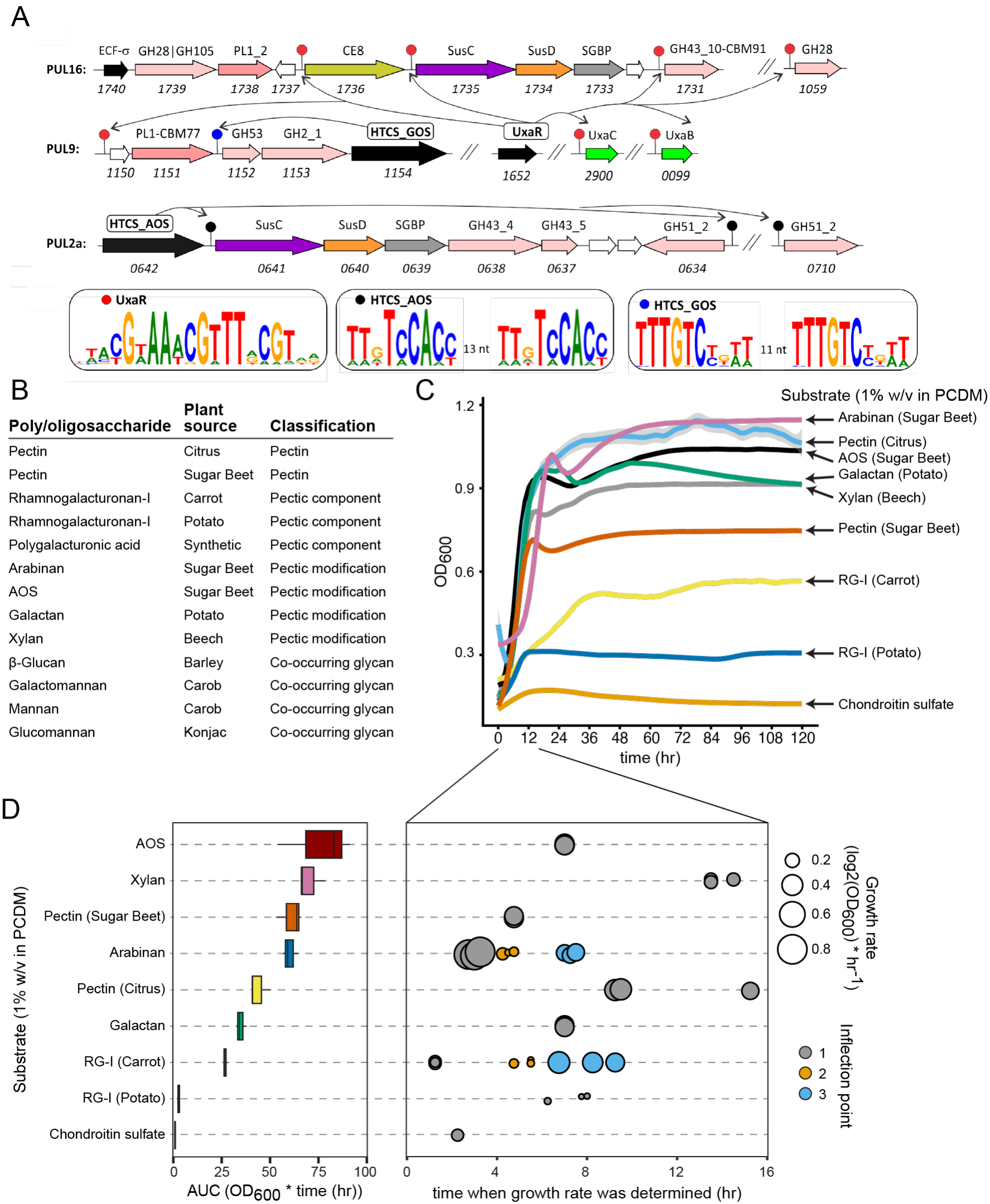
Genomic structure of putative pectin-degrading PULs and *in vitro* growth of *S. copri* strain BgF5_2 in the presence of diverse pectic glycan substrates. (**A**) Genomic structure of PUL 2a, PUL 9 and PUL 16. CAZyme and associated protein families are indicated by gene colors, and gene transcriptional orientation is indicated by arrowed gene symbols. For each PUL, a cognate transcription factor (TF) and predicted TF binding sites are indicated by circle markers and arrows. Candidate DNA binding motifs for three pectin-related TFs. (**B**) Polysaccharides selected for *in vitro* growth studies, their plant or animal origin and their predominant glycosidic linkages based on reported or experimentally determined data. (**C**) Summary of growth trajectories for *S. copri* BgF5_2 grown in a defined, minimal medium with each pectic glycan substrate supplied at 1% w/v. Triplicate cultures were supplemented with the indicated glycan, inoculated with *S. copri*, and growth was tracked (OD_600_) over 120 hours under anaerobic conditions. Curves indicate smoothed averages with 95% confidence intervals indicated by shading. For each technical replicate, growth curves were analyzed to determine key parameters, including when curves displayed multiple distinct inflection points typically indicating a transition between carbon sources. (D) Parameters for each growth condition,, including area under the growth curve (AUC; left panel) and growth rate (right panel) determined at each substrate transition. For growth rate measurements, the horizonal axis indicates the time at which each rate was determined and the size of the circle indicates the rate itself (log2(OD_600_)/hr).

### *Segatella copri* growth on pectin and associated glycan substrates

Homogalacturonan (HG), rhamnogalacturonan-I (RG-I), rhamnogalacturonan-II (RG-II) and xylogalacturonan (XGA) form the principal structural domains of pectin, though pectin is commonly modified by the addition of arabinose, galactose and xylose polymers. To characterize the metabolism of pectin and related polysaccharide substrates in *S. copri* BgF5_2, we first identified a set of pectin-relevant poly- and oligosaccharides, including pectin preparations from sugar beet and citrus, RG-I purified from potato and carrot, a preparation of rhamnogalacturonan from soy, galactan, polygalacturonic acid, arabinan, arabinooligosaccharides (AOS), and xylan (**Figure 1B**; see also **Supplementary Table 2**). To supplement these core pectin structures and common modifications, we also selected β-glucan, mannan, galactonmannan and glucomannan - glycans that frequently co-occur with pectins in their botanical sources. Our initial evaluation of this strain grown in a defined medium (*Methods*) containing each carbohydrate individually supplied at 1% w/v as the sole carbon source demonstrated robust growth (baseline-normalized maximum OD_600_ > 0.3) on all substrates except potato RG-I; in the later case, growth followed a sigmoidal curve terminating at a lower maximum OD_600_ (**Figure 1C**).

We further parameterized growth beyond maximum OD_600_ to include area under the growth curve (AUC, **Figure 1D**, left panel) and growth rate (**Figure 1D**, right panel) (see *Methods*). The most rapid growth was observed on arabinan (0.77 ± 0.05 OD_600_/hr), with most other growth rates in the 0.3-0.4 OD_600_/hr range. Slower growth rates were observed in the second phase of growth in the presence of arabinan (0.12 ± 0.03 OD_600_/hr), the first and second growth phases with potato RG-I (0.15 ± 0.02 and 0.10 ± 0.01 OD_600_/hr, respectively) and carrot RG-I (0.09 ± 0.003 OD_600_/hr). Slow (<0.2) to moderate (0.3-0.4) growth rates were not strongly correlated with maximum overall productivity (AUC), as the highest AUC observed was for cultures grown on AOS and xylan, both of which displayed only moderate growth rates. Additionally, although growth rates on citrus and sugar beet pectins were not significantly different, growth trajectories and AUC were distinct, with cultures grown on citrus pectin achieving maximum OD_600_ more rapidly (p < 0.05, t-test, **Supplementary Table 2B**). Together, these growth data demonstrate that *S. copri* BgF5_2 can broadly utilize pectinaceous and associated substrates as sole carbon sources.

We next explored the effects of combinations of mono- and polysaccharide pectin components on growth. We framed this analysis by subdividing pectic glycans into three categories: (i) pectin (sugar beet or citrus-derived), (ii) AOS (from sugar beet) and (iii) galactan (purified from potato). In these experiments *S. copri* BgF5_2 was cultured in the presence of 0.5% (w/v) of pectin, AOS or galactan, along with an additional carbohydrate comprising one or more pectic mono- or polysaccharides (also at a concentration of 0.5% w/v). Growth (OD_600_) was tracked over 120 hrs, and growth curves were parameterized to obtain metrics related to growth rate (OD_600_/hr) and culture productivity (maximum OD_600_, AUC. The results are summarized in **Supplementary Tables 3** and **4**; they revealed a complex pattern of growth trajectories when combinations of pectin-relevant polysaccharides were supplied as substrates. Growth on AOS with other co-substrates illustrated this complexity. Addition of citrus pectin or sugar beet pectin to AOS increased growth rate (+27% and +19%, respectively), while addition of potato RG-I or xylan decreased growth rate (-69% and -11%, respectively). Moreover, addition of pectin monosaccharides inhibited growth on their polysaccharide co-substrate: i.e. AOS:arabinose (-82% rate compare to AOS alone, p = 0.001; t-test), AOS:galactose (-39% rate, p = 0.019). Given these results, we proceeded to examine the transcriptional responses of PULs to the different carbohydrate structures.

### Transcriptional regulation of *S. copri* pectin-targeting PULs

To explore the predicted substrate responsiveness of the pectin-targeting PULs identified above based on their CAZymes, we grew *S. copri* BgF5_2 in minimal medium supplemented with citrus pectin, rhamnogalacturonan [from soy, potato (RG-I) or carrot (RG-1)], AOS, galactan, β-glucan, and xylan alone as well as with arabinose, galactose, glucose and lactose (see *Methods*). Cultures were harvested when their OD_600_ reached half-maximal values (as defined from the studies described above), and RNA-Seq was performed to characterize gene expression (see **Supplementary Table 5** and *Methods*). Additionally, we employed an established method for regulon analysis that incorporated both transcriptional data and operon structure analysis to identify candidate transcription factors and their putative binding sites (**Figure 1A, Table 1** and **Supplementary Table 1B**) (*18*).

**Table 1.** Predicted pectin-utilization regulons.

| **Locus Tag** | **PUL ID** | **Metabolic pathway (mcSEED)** | **Gene name (mcSEED)** | **Gene function (mcSEED)** | **Upregulated substrates** | **Regulon (predicted)** |
|---|---|---|---|---|---|---|
| 1652 |  | Hexuronates utilization | UxaR | Predicted transcriptional regulator, LacI family |  | UxaR* |
| 1552 |  |  | ExuT | Hexuronate transporter | RG-Ip, RGs |  |
| 2900 |  |  | UxaC | Uronate isomerase | PN, RG-Ip | UxaR* |
| 99 |  |  | UxaB | Altronate oxidoreductase | PN, RG-Ip, RGs, AOS | UxaR* |
| 361 |  |  | UxaA | Altronate dehydratase |  |  |
| 1577 |  |  | UxuB | D-mannonate oxidoreductase |  |  |
| 1578 |  |  | UxuA | Mannonate dehydratase |  |  |
| 362 |  |  | KdgR | Predicted transcriptional regulator, LacI family |  |  |
| 363 |  |  | KdgK | 2-dehydro-3-deoxygluconokinase | PN, RG-Ip, RGs | KdgR* |
| 364 |  |  | KdgA | 2-dehydro-3-deoxyphosphogluconate aldolase | PN, RG-Ip, RGs, AN | KdgR |
| 1731 | PUL 16 | Pectin utilization | GH43_10 | Putative RG-I-specific α-L-arabinofuranosidase | RG-Ip, RGs (weak) | UxaR* |
| 1733 | PUL 16 |  | SGBP_HG | Surface glycan binding protein | PN, RG-Ip, RGs, AOS, GN | UxaR |
| 1734 | PUL 16 |  | SusD_HG | Surface glycan binding lipoprotein | PN, RG-Ip, RGs, AOS, GN | UxaR |
| 1735 | PUL 16 |  | SusC_HG | Outer membrane TonB-dependent transporter | PN, RG-Ip, RGs, AOS, GN | UxaR* |
| 1736 | PUL 16 |  | CE8a | Putative pectin methylesterase 1 | PN, RG-Ip, RGs, AOS, GN | UxaR* |
| 1737 | PUL 16 |  | 1737 | hypothetical extracellular protein | PN, RG-Ip, RGs, AOS, GN | UxaR* |
| 1738 | PUL 16 |  | PL1_2 | Pectate lyase | RG-Ip (weak) | ECF_HG |
| 1739 | PUL 16 |  | GH28\|GH105 | α-1,4-galacturonidase | RG-Ip (weak) | ECF_HG |
| 1740 | PUL 16 |  | ECF_HG | RNA polymerase ECF-type sigma factor |  |  |
| 2078 |  |  | CE8 | hypothetical extracellular protein |  |  |
| 1059 |  |  | GH28 | α-1,2-galacturonidase | PN, RG-Ip, RGs | UxaR* |
| 1060 |  |  | 1447 | α-D-galactosidase β-L-arabinopyranosidase, truncated | AOS, AN, PN, GN, RG-Ip, RGs | UxaR* |
| 1150 | PUL 9 |  | 1150 | hypothetical extracellular protein | AOS, AN, PN, GN, RG-Ip, RGs | UxaR* |
| 1151 | PUL 9 |  | PL1_1 | Pectate lyase | PN, RG-Ip, RGs | UxaR |
| 1152 | PUL 9 | Galactan utilization | GH53 | Endo-β-1,4-galactanase | AOS, AN, PN, GN, RG-Ip, RGs | HTCS_GOS* |
| 1153 | PUL 9 |  | GH2_1 | β-1,4-galactosidase | AOS, AN, PN, GN, RG-Ip, RGs | HTCS_GOS |
| 1154 | PUL 9 |  | HTCS_GOS | DNA-binding response regulator (AraC family) |  |  |
| 2930 |  | Arabinose utilization | AraM | L-arabinose mutarotase | AOS, AN | AraR* |
| 2931 |  |  | AraP | L-arabinose/arabinobiose transporter | AOS, AN | AraR |
| 2932 |  |  | AraR | Transcriptional regulator (NrtR family) | AOS, AN | AraR |
| 2933 |  |  | AraD | L-ribulose-5-phosphate 4-epimerase | AOS, AN | AraR |
| 2934 |  |  | AraA | L-arabinose isomerase | AOS, AN | AraR |
| 2935 |  |  | AraA | Ribulokinase | AOS, AN | AraR |
| 2936 |  |  | GH51_1 | α-1,3/5-L-arabinofuranosidase | AOS, AN | AraR |
| 710 |  | Arabinan utilization | GH51_2A | α-1,3/5-L-arabinofuranosidase | AOS, AN, RG-Ic | HTCS_AOS* |
| 634 | PUL 2a |  | GH51_2B | α-L-arabinofuranosidase | AOS, AN, RG-Ic | HTCS_AOS* |
| 637 | PUL 2a |  | GH43_5 | extracellular exo-α-1,5-L-arabinanase | AOS, AN, RG-Ic | HTCS_AOS |
| 638 | PUL 2a |  | GH43_4 | endo-α-1,5-L-arabinanase | AOS, AN, RG-Ic | HTCS_AOS |
| 639 | PUL 2a |  | SGBP_AOS | Surface glycan binding protein | AOS, AN, RG-Ic | HTCS_AOS |
| 640 | PUL 2a |  | SusD_AOS | Surface glycan binding lipoprotein | AOS, AN, RG-Ic | HTCS_AOS |
| 641 | PUL 2a |  | SusC_AOS | Outer membrane TonB-dependent transporter | AOS, AN, RG-Ic | HTCS_AOS* |
| 642 | PUL 2a |  | HTCS_AOS | Hybrid two-component system regulator | AOS, AN, RG-Ic |  |

Given that PUL 2a, PUL 9, and PUL 16 were predicted to encode pectin degradation CAZymes, we hypothesized these loci would be the most transcriptionally responsive to growth on pectinaceous substrates (**Figure 1A**). Indeed, differential abundance analysis (see *Methods*) using glucose-grown cultures as reference controls highlighted the significant induction of the majority of CAZymes in each of these three PULs when the strain was grown in either citrus pectin or rhamnogalacturonans from soy, potato or carrot (**Figure 2**; **Supplementary Table 6**).

**Fig. 2:**
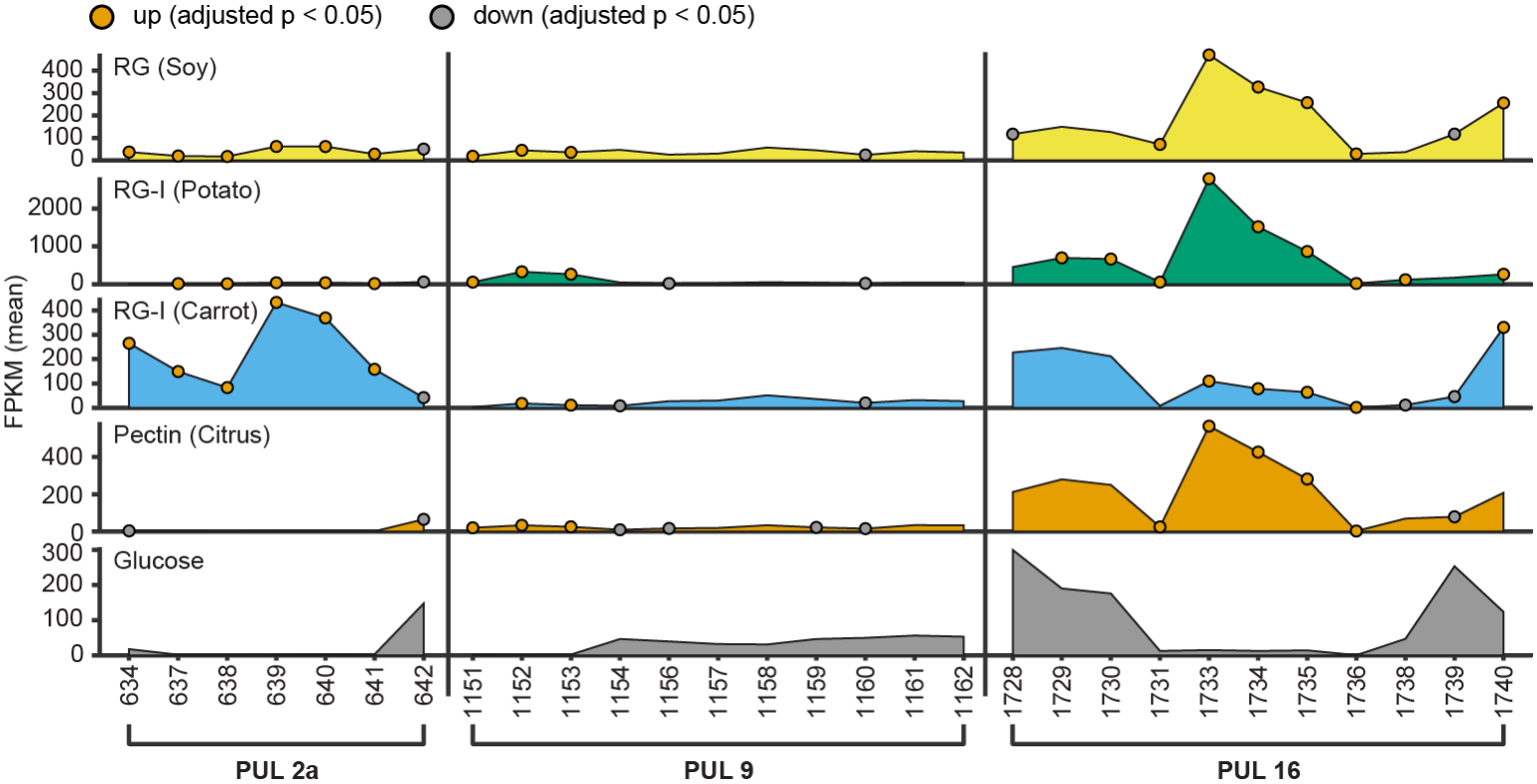
Transcriptional regulation of pectin-specific PULs. Transcriptional activity (FPKM, vertical axis) of genes (horizontal axis) encoded by PUL 2a, PUL 9 and PUL 16. The five panels display transcriptional activity in cultures grown in the presence of potato or carrot rhamnogalacturonan I (RG-1) soy rhamnogalacturonan (RG), citrus pectin, arabinan, galactan, AOS or glucose (the reference substrate). For each gene in each PUL, the results of differential expression relative to the reference condition are indicated by the presence (q < 0.05) or absence (q ≥ 0.05) of circles and colored by the direction of their response (orange, higher expression; grey, lower expression).

*PUL 16* – Elements of this PUL displayed the greatest upregulation (log_2_FD) across the largest number of pectin and RG substrates. In particular, differential gene expression analysis revealed a pronounced transcriptional activation in response to growth on potato RG-I (**Supplementary Table 6**). This response involved its predicted SGBP (01733; log_2_FD = 7.55, padj = 4.5×10^-90^), SusD (01734; log_2_FD = 6.91, padj = 2.0×10^-78^), and SusC (01735; log_2_FD = 5.94, padj = 1.0×10^-72^), indicating upregulation of glycan recognition and import machinery. A carbohydrate esterase (01736) was also induced (log_2_FD = 5.08, padj = 2.9×10^-12^), consistent with the need to de-esterify methylesterified RG polymers prior to further degradation. Genes encoding its CAZymes displayed lower magnitude but significant responses to pectin and RG substrates, including PL1_2 (01738; log_2_FD = 1.31, padj = 1.7×10^-7^). The predicted β-xylosidase from family GH43_10|CBM91 (01731, PUL 16), showed the highest transcriptional response with soy rhamnogalacturonan, which contains approximately 3.5% xylose, with soy rhamnogalacturonan being known to have xylan or xylose decorations at C-3 of the galacturonic backbone (**Supplementary Table 6**). In contrast, the dual-domain GH28|GH105 enzyme (01739) was modestly downregulated (log_2_FD = –0.57, padj = 4×10^-4^) compared to growth in glucose, but appeared constitutively expressed across all other conditions.

We also observed upregulation of the ECF-σ factor (01740; log_2_FD = 1.08, padj = 7.5×10^-10^). Although we were not able to predict its DNA binding sites, PUL 16 contains three discrete binding sites for a predicted LacI-family transcription factor for pectin metabolism, named UxaR (1652) that we recently identified in *S. copri* BgF5_2 (*16*). Candidate UxaR-binding sites were identifed upstream of the GH43_10|CBM91 (01731), SusC (01735) and CE8 (01736) genes in this PUL, as well as upstream of a non-PUL GH28 gene (01059) (**Figure 1A**).

*PUL 9* – In addition to three genes encoding CAZymes (PL1|CBM77, GH53 and GH2_1; 01151-01153) that are located upstream of its SusC/SusD (01156, 01157), this PUL contains four genes encoding SGBPs (01158-01161) and a peptidase (01162) downstream of its SusC/SusD tandem. Expression of the SusC/SusD pair, along with the SGBPs and peptidase are detectable (mean FPKM > 0) under glucose growth conditions, whereas the upstream CAZymes are not. Growth on pectin or RG induced expression of the upstream CAZymes while either suppressing or not affecting the downstream components of this PUL; interestingly, this pattern was strongest for potato RG (**Figure 2**). This expression pattern may be explained by the HTCS_GOS regulator (01154) positioned within PUL 9 and its predicted binding site identified upstream of a two-gene operon encoding GH53 (01152) and GH2_1 (01153) (see **Figure 1** and **Table 1**). In contrast, the most upstream gene in PUL 9 encoding PL1|CBM77 (01151) is preceded by another candidate UxaR-binding site, suggesting its co-regulation with PUL 16 genes via the UxaR regulon.

*PUL 2a* - *S. copri* BgF5_2 growth on all three RGs induced expression of this PUL; induction was strongest for carrot RG-I (**Figure 2, Supplementary Table 6**). All three PUL 2a CAZymes predicted to target arabinan were strongly upregulated during growth in the presence of carrot RG-I [GH51_2 (00634; log_2_FD = 3.91, padj = 3.34×10^-15^), GH43_5 (00637; log_2_FD = 6.42, padj = 3.72×10^-20^), and GH43_4 (00638; log_2_FD = 6.43, padj = 4.63×10^-20^)]. Similarly, strong induction was observed for all three CAZyme genes when the strain was grown in the presence of arabinan or AOS (**Supplementary Table 6**). This PUL encodes the HTCS_AOS regulator (00642) with predicted binding sites located upstream of the genes encoding GH51_2 (00634) and SusC (00641; **Figure 1A** and **Table 1**). As such, these patterns of gene expression and the predicted activities of its CAZymes support the notion that this PUL contributes to arabinan/AOS degradation, in particular in the carrot RG-I context. This observation supports predictions of higher arabinan substitution in carrot compared to soy and potato pectins (see **Supplementary Table 2** for monosaccharide compositions).

We also extended our regulon analysis to consider the transcriptional responses of genes involved in utilizing monosaccharides released from pectin degradation. Galacturonate is a hexuronic acid that is a common building block of all types of pectin polysaccharides. The reconstructed UxaR regulon (**Table 1**) includes UxaC (02900) and UxaB (00099), two cytoplasmic enzymes involved in galacturonate utilization. While UxaB was induced 5-7 fold on all pectinaceous substrates, UxaC was only responsive to pectin and potato RG-I (**Supplementary Table 6**). The reconstructed KdgR regulon is operated by another LacI family transcription factor (00362) and includes KdgK (00363) and KdgA (00364), enzymes involved in the utilization of 2-dehydro-3-deoxygluconate (KDG), a downstream product of galacturonate catabolism. The predicted KdgR regulon genes were upregulated 2-4-fold when BgF5_2 was grown on pectin, potato RG-I, soy RG and arabinan. Other galacturonate utilization genes that were moderately upregulated on potato RG-I potato and soy RG encode the hexuronate transporter ExuT (01552), KduI (01551), and KduD (00794). KduI and KduD are involved in catabolism of unsaturated glucuronate; however, these genes do not belong to the above reconstructed transcription factor regulons and therefore their regulatory mechanisms are currently unknown.

Arabinose is a major monosaccharide in arabinan; it is utilized via a dedicated pathway controlled by the NrtR-family regulator AraR in both *Segatella* and *Bacteroides* species (*19*). The reconstructed AraR regulon in *S. copri* BgF5_2 includes the *araMPRDAB-GH51_1* operon encoding an arabinose transporter and all catabolic enzymes involved in arabinose utilization, as well as a periplasmic α-arabinofuranosidase (GH51_1). All AraR-regulated genes from the *ara* operon were highly upregulated in the arabinan and AOS growth conditions (**Supplementary Table 6**). Catabolic pathways for other monosaccharides found in pectic sustrates (galactose, glucuronate) did not reveal a significant fold difference in expression during any pectin-related growth conditions relative to reference glucose controls. Finally, *S. copri* BgF5_2 lacks the genes for rhamnose utilization pathway.

Given that at least three distinct PULs identified in *S. copri* BgF5_2 contribute to pectin metabolism in *S. copri* BgF5_2, we next expanded our analysis to identify patterns of gene expression that incorporate not only individual PUL-level expression but also pectin-responsive sets of genes across multiple PULs and non-PUL CAZymes.

### Co-expression network analysis

We performed a correlation-based co-expression analysis to identify clusters of co-regulated CAZymes and associated proteins within, outside and across predicted PUL boundaries. To do so, we correlated normalized gene expression values for all 298 CAZymes and associated proteins across a set of 17 growth conditions that included the single carbohydrate pectic glycans as well as the polysaccharide/monosaccharide mixtures to broadly survey co-expression relationships (**Supplementary Table 7**). We filtered the correlation matrix to include only pairs of genes displaying high positive correlation (ρ >= 0.5) and plotted the correlation network (see *Methods*).

A key product of this analysis was sets of co-expressed genes, denoted as co-expressed clusters (see **Supplementary Table 8** the list of genes in each of the 24 clusters). As expected, PUL-encoded enzymes display coordinated transcriptional behavior, with genes from the same PUL often clustering together into discrete co-expression clusters, although this analysis identified additional expression units within, and in some cases across, predicted PUL boundaries. For example, elements of PUL 2a exclusively clustered within co-expression Cluster 5, whereas PUL 9 CAZymes were split between Clusters 9, 12 and 13 and PUL 16 CAZymes split across Clusters 18 and 19 (**Supplementary Table 8**).

Although the coexpression network spanned both pectic and other commonly co-occuring glycans and substituent monosaccharides, we further focused our analysis on pectin-related expression patterns. To do so, we filtered the full, 24-cluster network to include clusters containing or directly correlated to (ρ ≥ 0.95) PUL 2a, 9 or 16 genes (**Figure 3A**). Cluster 5 encompasses PUL 2a separately from PUL 2b, and includes the predicted arabinases GH43_4 (00638) and GH43_5 (00637), α-L-arabinofuranosidase GH51_2 (00634), SGBP (00639), and SusC and SusD (00641 and 00640) contributing to capture, import, and degradation of pectic arabinan. All above PUL2a genes belong to the reconstructed regulon of HTCS_AOS (0642). Cluster 9 includes the PL1|CBM77 of PUL 9, along with a non-PUL GH28, both from the reconstructed UxaR regulon. Cluster 12 includes the galactanases GH53 (01152) and GH2_1 (01153) from PUL 9 that are predicted to be regulated by a cognate HTCS_GOS (01154). Cluster 13 captures the additional SGBP (01161) and peptidase (01162) of PUL 9. Cluster 18 (GT4 and GH57_3) and C19 (SusD, SusD and SGBP) only (and completely) include PUL 16. Interestingly, although we limited this analysis to pectin-targeting PULs and correlated genes, we identified the 32-gene Cluster 2 marked by CAZymes related to α-glucan metabolism. The presence of this cluster in the filtered network is likely driven by the colocalization of PUL 2a and 2b in the genome, even though these PULs display distinct substrate preferences (**Supplementary Table 8A**).

**Fig. 3:**
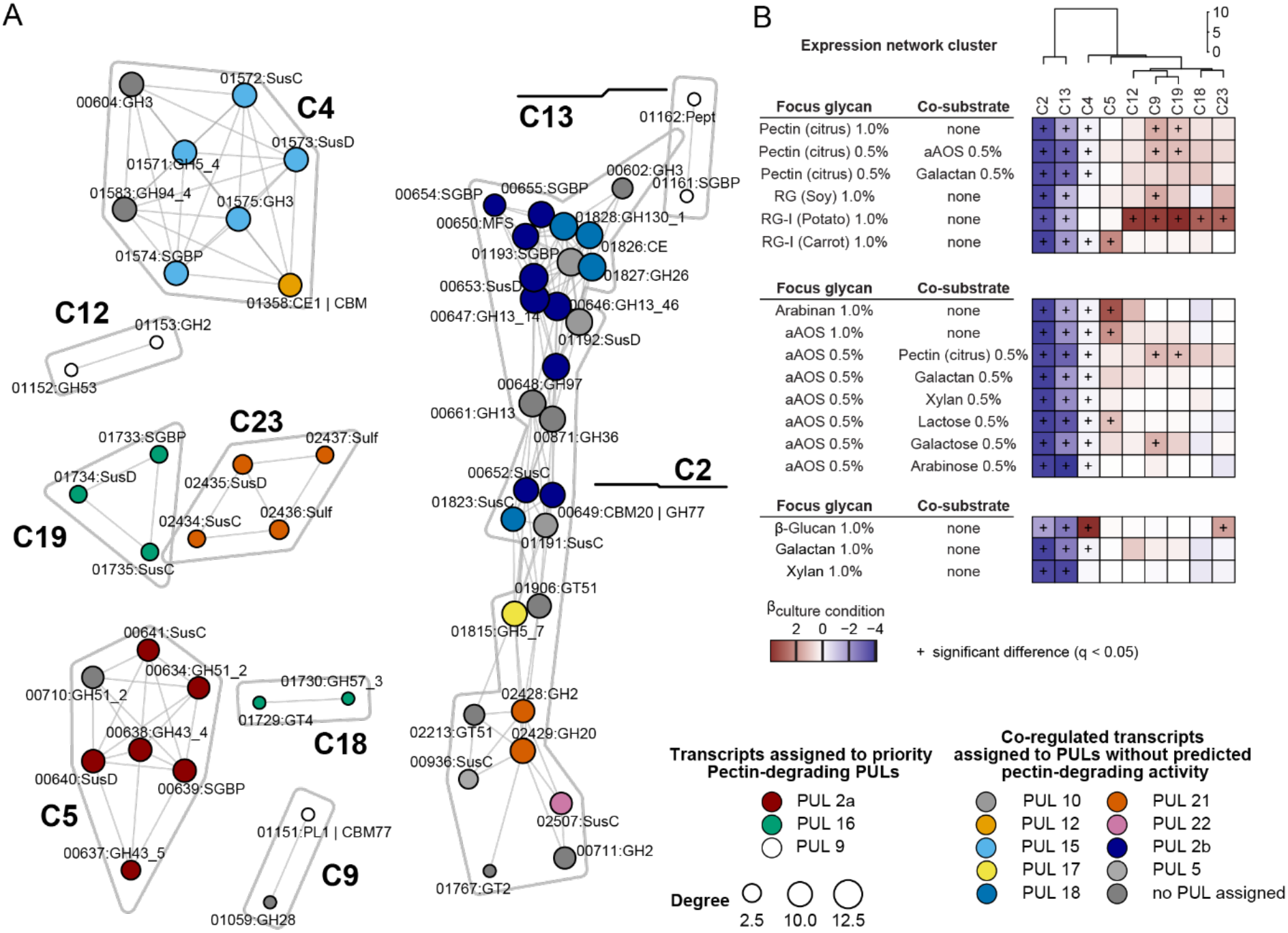
Gene co-expression network for *S. copri* CAZymes and associated proteins. Normalized expression values for each gene across all experimental conditions and replicates were correlated to determine co-expression and edges filtered to include only strong, positive correlations (ρ *≥* 0.95). (**A**) A network diagram constructed from these edges, and filtered to include only PUL 2a, PUL 9 and PUL 16 components and other genes connected through first-order (direct) relationships. Edge width indicates the strength of correlation, circle size indicates the degree of connectivity, and the color of each circle indicates PUL membership. Discrete clusters (see *Methods*) are bounded by grey hulls and are labeled (e.g. Cluster 1, “C1”). (**B**) Transcriptional response of each cluster across each growth condition. Each growth condition contains one ‘focus glycan’ and a subset include one or more ‘co-substrates’, indicated at left. For each cluster, a linear model was used to identify significant variation in average expression (mean, z-scored transcript abundance) was modeled across all growth conditions, and the heatmap scale indicates the estimated marginal mean for each contrast relative to the glucose reference condition (*Methods*). Significant differences (q < 0.05) are indicated by ‘+’. The heatmap was hierarchically-clustered column-wise to group co-expression clusters by similar transcriptional regulation patterns across the glycan growth conditions tested. CAZyme and associated protein family abbreviations: glycoside hydrolases (GH), carbohydrate esterases (CE), polysaccharide lyases (PL), glycoside transferases (GT), epimerases (EPI), isomerases (ISO), peptidase (Pept), surface glycan binding proteins (SGBP), sulfatases (Sulf), carbohydrate-binding modules (CBM), hybrid two-component system (HTCS), extracytoplasmic function sigma factor (ECF-σ), extracytoplasmic function anti-sigma (anti-σ), FGGY family carbohydrate kinase major facilitator family transporter (MFS), SusC-like TonB-dependent outer membrane transporter (SusC), and SusD-like glycan-binding protein (SusD).

Using these clusters as transcriptional units spanning and/or encompassing specific PULs, we examined their responses to pectins, arabinans, or other co-occurring glycans, either alone or in combination (**Figure 3B**). To do so, the expression of each gene assigned to each cluster was standardized across all samples, then averaged within each *in vitro* growth condition to create an aggregate expression score for each combination of cluster and condition (**Supplementary Table 8B**). Growth in the presence of citrus pectin induced expression of Clusters 4, 9 and 19, even when AOS was also added as an additional growth substrate. Growth on potato RG-I induced Clusters 9, 12, 18, 19 and 23, matching the strong response described above of PULs assigned to these clusters. Growth on soy RG only partially mirrored the response to potato RG-I, while the carrot RG-I induced distinct responses in Clusters 4 and 5. Addition of galactan to the citrus pectin growth condition dominantly suppressed expression of the pectin-responsive co-expression clusters (**Figure 3B**). Growth in the presence of arabinan or AOS strongly induced Cluster 5 and, to a lesser extent, Cluster 4. Growth in the presence of both citrus pectin and AOS induced both Clusters 9 and 19. Addition of either galactan or xylan also blunted the AOS induction of Cluster 5. Growth in the presence of β-glucan strongly induced Clusters 4 and 23. Growth in galactan mildly but significantly induced Cluster 4 and suppressed Clusters 2 and 13 as in other conditions (**Supplementary Table 8B**). Cluster 2 and also Cluster 13 expression was closely tied to glucose exposure (i.e., the reference condition for differential expression testing) and was suppressed by nearly all other pectic glycan exposures (**Figure 3B**).

Taken together, these data suggest a distinct prioritization of pectin relative to its substituent components rhamnogalacturonan, arabinan and galactan and other commonly co-occuring glycans. Specifically, the transcriptional landscape of *S. copri* BgF5_2, viewed through the lens of clusters of co-expressed genes and the PUL elements they capture, supports the notion that arabinans (specifically AOS, here) occupy the lowest priority within this hierarchy. Addition of either citrus pectin or galactan to AOS-grown cultures shifted transcription away from the Cluster 4 and Cluster 5-driven patterns observed for AOS alone. The co-expression profile induced by growth on citrus pectin, with or without AOS added, is again shifted away from the prominent Cluster 9, Cluster 19 signal, suggesting that of these pectinaceous substrates, galactan exerts a dominant effect on transcriptional responses and is a priority substrate for BgF5_2 (**Figure 3B**).

### Activity profiling of cell lysates from cultures grown on pectic and related glycan sources

Given the complex growth and transcriptional activities we observed, we next evaluated membrane-bound, periplasmic or cytoplasmic CAZyme activities through enzymatic assays conducted on pelleted cell lysates derived from cultures grown on galactan, arabinan, pectin and xylan. This approach aimed to determine whether growth on defined polysaccharides triggers the production of enzymes targeting non-cognate substrates, thereby providing experimental evidence of cross-induction and the specificity of substrate-driven enzyme expression.

Cultures of *S. copri* were grown in defined medium containing individual pectic or related glycans for 48 hours, after which cells were harvested by centrifugation, lysed and assayed for the ability to hydrolyze a range of substrates (see **Figure 4A** and *Methods*). Enzymatic activity was determined based on the changes in the concentration of reducing equivalents, expressed as mM glucose for each triplicate assay (see *Methods*). Each lysate displayed the ability to degrade the glycan that its parent culture was grown on. For cultures containing arabinan, potato RG-I, carrot RG-I, xylan and galactan, this activity was stronger that that observed when lysates were exposed to glycans different than that used to grow the parent culture (**Figure 4B; Supplementary Table 9A**). A notable exception was observed for lysates of cultures grown on citrus pectin, which displayed an equal or greater activity against galactan, potato RG-I and sugar beet pectin than the parent culture glycan, consistent with the expectation that these substrates contain an appreciable arabinogalactan side chain component (*19, 20*).

**Fig. 4:**
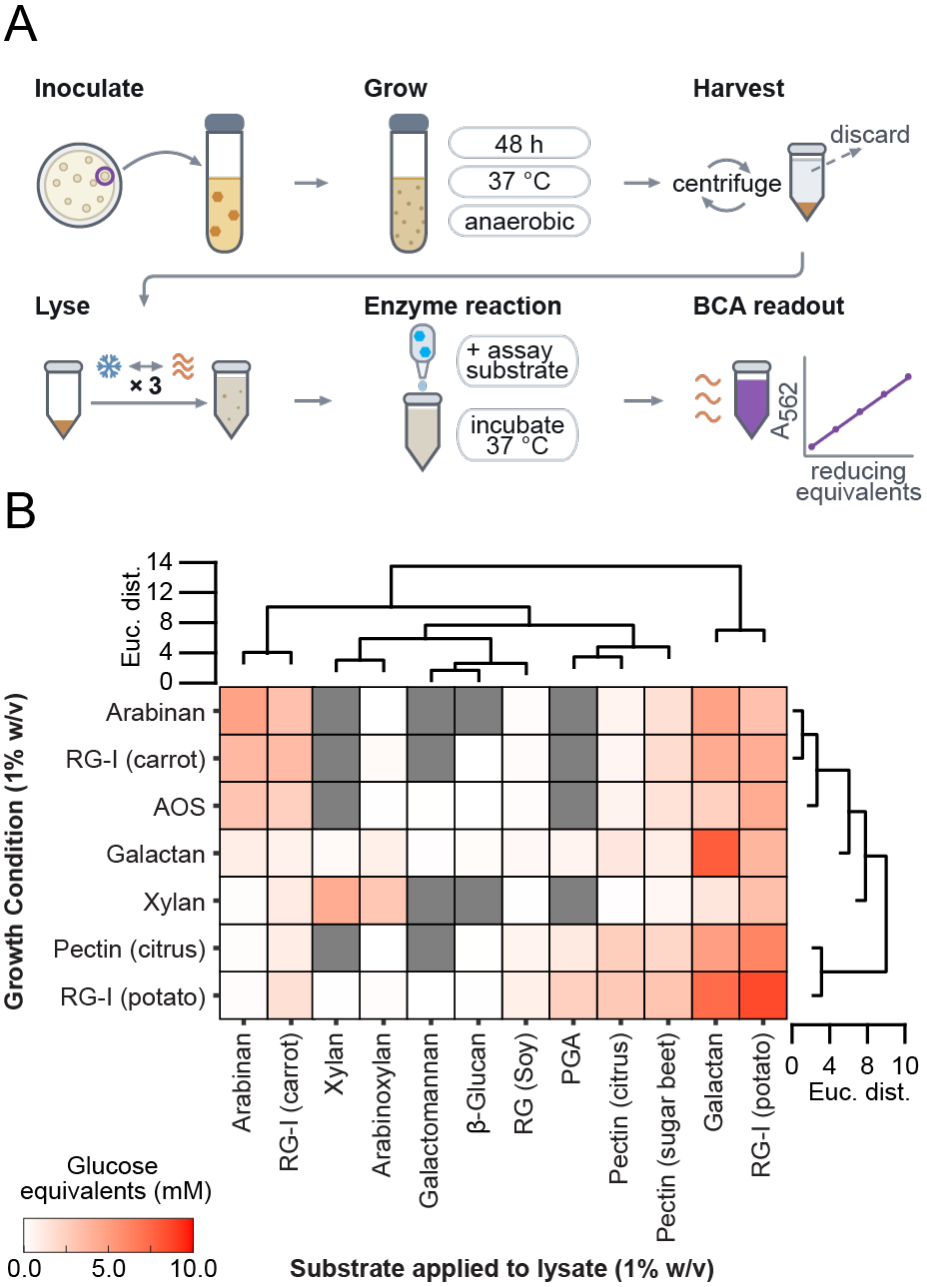
Biochemical activity of cell lysates prepared from *in vitro* cultures of *S. copri* growth on various pectic glycans. **(A)** Experimental design. **(B)** For each experiment, *S. copri* BgF5_2 was grown in the presence of the indicated glycan or glycans (horizontal axis) for 48 hours, after which time cells were harvested by centrifugation. Cell pellets were lysed, protein concentrations standardized, and fractions were incubated with the indicated glycan (vertical axis). Activity was determined using the DNS approach (*Methods*) and is expressed within each heatmap grid element as glucose equivalents (mM). The rows and columns of the heatmaps were hierarchically clustered based on the cell pellet results (A) in order to identify growth conditions with similar lysate biochemical activities. Grey shaded cells indicate values which fell below the lower bound of our standard curve.

When replicate culture lysate results were averaged and patterns of biochemical activity were hierarchically clustered (see *Methods*) patterns emerged, such that lysates prepared from cultures grown on sugar beet pectin, carrot RG-I and arabinan/AOS formed a discrete cluster, while lysates from galactan and potato RG-I formed another (**Figure 4B**). Other parent cultures displayed a more diffuse clustering pattern across the range of assays conditions. We interpreted these results as highlighting the similarity in polysaccharide composition between carrot RG-I and arabinan and, separately, between galactan and potato RG-I.

### A molecular model for pectin degradation in *S. copri* BgF5_2 based on PUL structure, co-expression analysis and predicted subcellular localization

Combining PUL structure along with co-expression signals and predicted subcellular protein/enzyme localization, support a model where CAZymes primarily from PUL 16, but also from PUL 8 and PUL 12 and various ‘orphan’ (non-PUL) CAZymes, coordinate pectin (including methylated homogalacturonan and xylogalacturonan) degradation in *S. copri* strain BgF5_2 (**Figure 5**).

**Fig. 5:**
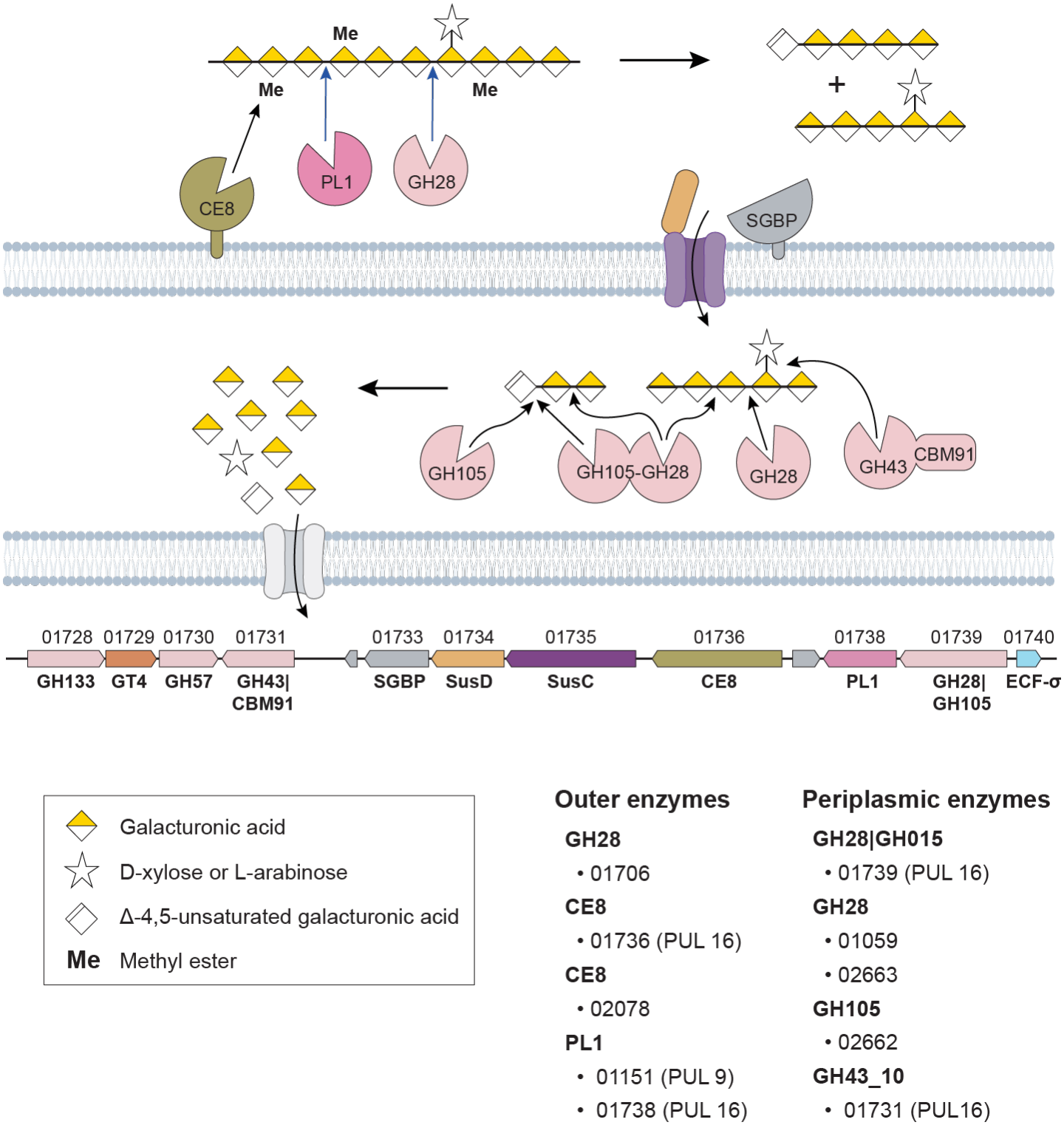
A proposed molecular model of pectin glycan metabolism in *S. copri* BgF5_2. The model illustrates the predicted subcellular organization of selected pectinolytic enzymes in *S. copri* BgF5_2, the specifically of pectin-specific CAZymes, associated transporters and binding proteins, including those of PUL 16. Enzyme localization is based on predicted N-terminal signal peptides and lipoprotein modification motifs (see *Methods*, **Supplementary Table 1**). The model is simplified, and not all structural components are shown, including the peptidoglycan layer.

As *S. copri* BgF5_2 cells interact with pectin, the extracellular carbohydrate esterase (01736), lyase (01738) and periplasmic GH28|GH105 (01739) and GH43_10|CBM91 (01731) pectin-degrading enzymes of PUL 16 begin to process the polysaccharide. Importantly, the carbohydrate esterase of PUL 16 and a non-PUL CE8 (02078) catalyze demethylesterification of the pectin core homogalacturonan. Based on CAZyme activity predictions relative to an experimentally-validated set of enzyme activities, we hypothesize that the GH43_10|CBM91 (01731) enzyme removes any xylose substituents on the homogalacturonan, while PL1_2 (01738), PL1|CBM77 (01151) and one or more of three non-PUL GH28 (01706, 01059, 02663) enzymes in *S. copri* depolymerize the homogalacturonan backbone (*8*). The δ-4,5 unsaturated oligomers and other oligosaccharide depolymerization products are then captured by SGBP (01733) and imported into the periplasmic space by SusC (01735) and SusD (01734). In the periplasm, the dual-domain enzyme GH28|GH105 (01739), as well as an orphan GH105 (02662) catalyze the further degradation of both polygalacturonate oligomers and unsaturated homogalacturonan oligomers into monomeric products that are then transported into the cytoplasm via the MFS-family ExuT (01552) transporter (**Supplementary Table 1**) and enter central carbon metabolism.

## DISCUSSION

This study describes the robust enzymatic machinery used by *S. copri* BgF5_2 to metabolize elements of pectin, a glycan that not only is likely a key bioactive component of MDCF-2 but is also the most complex and variable terrestrial glycan in the human diet. Further, the enzymatic and transcriptional dissections of these enzymes and their function are relevant to the MDCF-2 therapeutic context, as many pectin-targeting CAZymes, both within and outside PULs, are conserved between BgF5_2 and related *S. copri* MAGs identified in human studies to be associated with MDCF-2-associated anthropometric recovery (*3, 6*). Such cross-disciplinary efforts, combining comparative genomic, biochemical and transcriptional analyses, provide the opportunity to interrogate the specificity and potency of glycan-mediated bioactivity in microbiota-directed foods, laying important groundwork for improving existing and/or identifying new therapeutic strategies to treat childhood undernutrition.

Co-expression network analysis provides a systems-level framework that treats gene expression as an interconnected system. This approach enables the identification of coordinated gene expression patterns and reveals functionally-related genes and regulatory modules that may not be apparent from single-gene analyses or PUL structures alone, thereby strengthening the interpretation of polysaccharide-responsive pathways and functional specialization in *S. copri*. This analysis, considered alongside transcriptional regulon predictions, indicates that *S. copri* BgF5_2 responds to galactan, especially by induction of the two galactanases from families GH2_1 (01153) and GH53 (01152) of PUL9 (**Fig. 5**). A similar *Bacteroides thetaiotaomicron* PUL encoding a GH53 and GH2 but no PL1 has been biochemically characterized, showing that the extracellular and endo-acting enzyme GH53 is essential for growth on galactan (*21*). In accordance with this report, we also find that the GH53 enzyme (01152) of *S. copri* BgF5_2 PUL9 is the only β-galactosidase predicted to be located extracellularly, and thus is essential for galactan degradation (**Supplementary Table 1**).

Arabinan degradation is mediated by the coordinated activity of multiple CAZymes targeting distinct polysaccharide components. Several α-L-arabinofuranosidase encoded by PUL2a contribute to arabinan degradation and cluster together in co-expression network cluster 5, while enzymes of PUL2b, which are predicted to target α-glucans, are found in cluster 2 (**Fig. 3**). A similar co-localization of arabinan and α-glucan-targeting enzymes is also frequently encountered in diverse species such as *Bacteroides cellulosilyticus* (*22*), *Bacteroides ovatus* (*23*), and *Flavobacterium* johnsonia (*24*). Although these two glycan-degradation pathways are differentially regulated (**Fig. 2** and **Fig. 3**), the co-localization of their degradation enzymes within predicted PULs (e.g., PUL2) may be linked to the frequent co-occurrence of α-glucans and arabinan in edible plants such as chickpeas, which contain both α-glucans and rhamnogalacturonan I (RG-I) with arabinan side chains (*25*).

Co-expression cluster 9 groups together the non-PUL-encoded GH28 enzyme (01059) with the PL1 lyase (01151) from PUL9, predicted to target pectin. Another example of how non-PUL enzymes and PUL enzymes complement each other can be seen in cluster 10, where enzymes of PUL 8 and 12, predicted to target glucuronoarabinoxylan and arabinoxylan respectively, are found, together with the non-PUL enzymes GH115 (02032), which is likely acting as a xylan exo-α-1,2-(4 O-methyl)-glucuronosidase and a L-arabinose isomerase (02638; **Supplementary Table 8**); these observations demonstrate how co-expression network analysis can be used to identify genes outside predicted PUL boundaries that contribute to the degradation of specific carbohydrates.

Co-expression cluster 3 shows the coordinated induction of multiple genes encoding glycosyltransferase of families GT2, GT4 and GT26 when grown on a 1:1 (*w:w*) mixture of AOS and arabinose (**Supplementary Tables 7 and 8**). This observation suggests that exposure to this mixture activates cell-surface glycan remodeling or polysaccharide biosynthesis.

The larger cluster 2 comprises enzymes with diverse predicted substrate specificities, including glucomannan- and α-glucan-targeting activities, from PUL18 and PUL2b. The lack of clear separation between these substrate specificities within this large module likely reflects the fact that only pectins, β-glucan, and xylan were used in our growth assays, and not glucomannan or α-glucan. However, when previously published transcriptional responses to glucomannan (*5*) were included in our analysis, cluster 2 separated the α-glucan targeting enzymes of PUL2b and the enzymes predicted to target glucomannan and

β-glucan of PUL 18 (**Supplementary Table 8**). This observation illustrates the dynamics of gene expression and how incorporating a broader range of polysaccharides in transcriptional analyses can improve the resolution of substrate-specific gene expression patterns and thereby facilitate the identification of enzymes involved in the degradation of specific carbohydrates.

Overall, this work supports the hypothesis that *S. copri* plays a key role in the breakdown of MDCF-2 components using a number of glycan utilization systems comprising coregulated PUL and non-PUL components that provide versatility and adaptability to fine changes in the molecular structure and composition of dietary glycans. The identification of specific PULs and CAZymes involved in this process provides a molecular framework for the identification of prebiotics aimed at improving gut health and growth outcomes in malnourished children.

## MATERIALS AND METHODS

### Genome sequencing and annotation

The genome sequence for the *S. copri* type strain BgF5_2 has been published (*6, 14*). CAZymes and PULs were identified in these genomes using the CAZy classification approach (*7*). Protein localization was predicted (26 May 2026) using SignalP (v6.0; (*26*)) and DeepLocPro (v1.0; (*27*)) based on the identification of bacterial signal peptides present in the amino acid sequences of proteins of interest. Predicted SGBPs were annotated based on their location in PULs, extracellular localization, and being lipoproteins, and reference sequences using the InterProScan tool and reference sequences contained in the InterPro database (Interpro 108.0, accessed on 6 May 2026; (*28, 29*)).

### Growth of *S. copri* BgF5_2 in carbohydrate-deficient defined medium

The following glycans were tested: arabino-oligosaccharides (Courtesy of Jesper Holck; (*20*)), arabinan (Megazyme, CAS 11078-27-6), arabinose (Sigma, CAS Number: 5328-37-0), arabinoxylan (Megazyme, CAS 9040-27-1), β-glucan (Megazyme, CAS 9041-22-9), citrus pectin (Sigma, CAS 9000-69-5), chondroitin sulfate (Thermo Fisher Scientific, J66156.06), galactan (Megazyme, CAS 9037-55-2), galactose (Fisher, CAS 59-23-4), glucose (Sigma-Aldrich, CAS G8270), galactomannan (Megazyme, CAS 11078-30-1), lactose (Sigma, CAS 5965-66-2), mannan (Megazyme, CAS 9036-88-8), glucomannan (Megazyme, CAS 11078-31-2), polygalacturonic acid (Sigma-Aldrich, CAS 9049-37-0), potato RG-I (Megazyme, CAS 39280-21-2), sugar beet pectin (Courtesy of Jesper Holck; (*30*)), beechwood xylan (Megazyme, CAS 9014-63-5), soy rhamnogalacturonan (Megazyme; CAS 39280-21-2) and carrot RG-I (*31*). All glycans were prepared at a concentration of 2% (w/v) in autoclave-sterilized MilliQ water and autoclaved at 121°C for 15 minutes prior to use.

Cryopreserved stocks of *S. copri* Bg5F_2 were used to inoculate a Brain–Heart Infusion (BHI, Difco, 241830) agar plate containing 10% horse blood. Plates were incubated in an anaerobic chamber (Coy Laboratory Products, Grass Lake, MI, USA; Gas Mix containing 5% H_2_, 20% CO_2_, and 75% N_2_) at 37°C. To standardize inoculated for growth studies, single colonies were picked after two days of growth and inoculated into 10 ml Wilkins-Chalgren broth (WC; Neogen, Cat 50-201-5765; prepared following manufacturer’s instructions) and cultured overnight anaerobic conditions. After a 16 hour incubation, a 1:100 dilution was made into 10 mL of WC broth, and cultures were incubated under the same conditions for an additional 6 hours or until a minimum increase OD_600_ of 0.35 had been achieved. *Prevotella copri* defined medium (PCDM) was prepared according to a published protocol (*12*) with slight modifications [1 mL of a solution containing 1.9 mM haematin (Sigma-Aldrich, Cat. #H3281) and 0.2 M L-histidine (Sigma-Aldrich, Cat. #H6034) was added to each liter of medium) (*6*)]. Subsequently, the WC broth culture was diluted in 2X PCDM with no added carbon source to a final OD_600_ of 0.06. For each series of growth studies, 1X PCDM with each carbon source was prepared by combining equal volumes of 2% carbon source in water and 2X PCDM pre-inoculated with *S. copri*, resulting in a final concentration of 1% w/v for each substrate and *S. copri* at OD_600_ of ∼0.03. The growth conditions tested under these conditions were; citrus-pectin 1%, galactan 1%, citrus-pectin 0.5% with AOS 0.5%, citrus-pectin 0.5% with galactan 0.5%, carrot RG-I 1%, potato RG-1 1%, soy RG 1%, xylan 1%, AOS 0.5% with arabinose 0.5%, AOS 0.5% with galactose 0.5%, AOS 0.5% with lactose 0.5%, galactan 0.5% with AOS 0.5%, xylan 0.5% with AOS 0.5%, AOS 1% and arabinan 1%, glucose 1%, and β-glucan 1%.

All incubations were prepared in 24-well plates (MERCK, Nunc^®^ Non-Treated Multidishclear bottom) and sealed (Thermo Scientific, MicroAmp™ Optical Adhesive Film), except for glucose cultures, which were assembled in 14 mL round-bottom tube (Corning, Cat # CLS352051). Sterility of all substrates was checked by setting up the same conditions as described above with sterile, uninoculated 2X PCDM. A total culture volume of 1 mL in triplicate was used for growth studies, RNA-sequencing, and enzymatic assays.

Growth data were exported from the Agilent Gen5 software, imported into R (v4.4.2) (*32*), and visualized using ggplot2 (v3.5.2; (*33*)). Average absorbance trends over time were calculated across technical replicates within each experimental group and plotted with

### Cell lysate assays of *S. copri* CAZyme activity after growth on various substrates

***Endpoint assays*** *-* Triplicate cultures of *S. copri* BgF5_2 were grown as described above for 48h in the presence of a single glycan preparation (either citrus-pectin 1%, potato RG-I 1%, carrot RG-1 1%, AOS 1%, arabinan 1%, galactan 1%, xylan 1%). Cell pellets were freeze-thaw cycled between -20 °C to 37 °C five times with at least 3 hours of freezing for each cycle, and 30 minutes at 37 °C, after which time lysates were preserved at -20 °C. Total protein concentration was measured using BCA (ThermoFisher; Cat. no. A55860) using BSA (bovine serum albumin) as a standard; lysates were standardized to 2 mg/ml in milliQ H_2_O. The pelleted fraction was collected by 5 min centrifugation at 6,000 x g and resuspended in 0.5 ml milliQ water.

Reactions were performed in clear-bottom 96-well plates (Greiner bio-one, Cat 655101) in a final volume of 100 µl, with 0.5 % v/w substrate (5 mg/ml), 50 mM MIB buffer pH 6 (sodium malonate: imidazole: boric acid at a molar ratio of 2:3:3), and the pelleted fraction was added to yield a final protein concentration of 0.5 mg/mL. The enzymatic reactions were performed by letting the pelleted fraction react with a single substrate. The reaction was allowed to progress for 24 hours at 37 °C, after which 100 µl DNS (Sigma Aldrich, prepared according to manufacturer protocol). A glucose standard (0.2-2.0 mg/ml) was heated along with the samples. Blank reactions were prepared with each 0.5 % w/v substrate and protein solution, and any degradation was immediately terminated with 100 µL DNS. All samples were heated for 15 min in a water bath at 95°C, and the absorbance was measured at 540 nm. The degree of degradation was calculated by converting to glucose equivalents using the glucose standard, adjusting for the blanks, and determining the average and standard deviation across each set of triplicate samples.

### RNA-sequencing

Six 1 mL replicates were grown in *S. copri* defined medium supplemented with each carbon source (see **Supplementary Table 5** for a complete list of conditions) to mid-log phase (defined as the time at which OD_600_ reached half of the total increase relative to baseline OD). Cultures were harvested and pairs of replicates were pooled, yielding three 2 mL pooled samples per substrate. The pooled samples were withdrawn from the anaerobic chamber, harvested by centrifugation at 6,000 x g for 5 min at 4°C, the supernatant was removed, and the remaining pellet was flash frozen in liquid nitrogen prior to storage at - 80°C. cDNA libraries were prepared using the Illumina Stranded Total RNA Prep Ligation with Ribo-Zero Plus kit, following the manufacturer’s protocol (Illumina, San Diego, CA, USA). The libraries were normalized, pooled, and sequenced on an Illumina NovaSeq system using S4 flow cells (paired-end 150 nt reads; 9.91 × 10^5^ ± 6.54 × 10^4^ reads per sample). Sequencing reads were quality-trimmed and adapter sequences removed using trimgalore (v0.6.4; (*34*)), with reads shorter than 100 bp discarded. The remaining reads were used to quantify *S. copri* BgF5_2 genes using kallisto (v0.43.0; (*35*)).

### Differential expression analysis

RNA-seq count data and metadata were imported to R (4.4.2; (*32*)). Data were cleaned and formatted using dplyr (1.1.4; (*36*)) and tibble (3.2.1; (*37*)) with non-integer values rounded to the nearest integer. Transcriptional dataset normalization and differential expression analyses were performed using DESeq2 (1.46.0; (*38*)), with “Glucose 1%” as the reference condition. Genes were identified as differentially expressed if they exhibited an false discovery rate-adjusted p-value ≤ 0.05 and an absolute log_2_ fold change ≥ 1. Additional packages used for visualization and analysis included ggplot2 (3.5.2; (*33*)), plotly (4.10.4; (*39*)), reshape2 (1.4.4; (*40*)), rstatix (0.7.2; (*41*)), tidyr (1.3.1; (*42*)), and readxl (1.4.5; (*43*)).

### Gene Co-expression Network Analysis

Normalized gene expression data generated by DESeq2 were filtered to include only CAZyme-encoding genes. Pairwise Pearson correlation coefficients were calculated between all gene pairs using the ‘cor()’ function in base R with pairwise complete observations, and highly correlated gene pairs were defined using a threshold of r ≥ 0.95. Highly correlated pairs were extracted and the resulting correlation matrix was used to generate a network graph using igraph (v2.1.4; (*44*)) and ggraph (v2.2.1; (*45*)), where nodes represent genes and edges represent co-expression relationships. Gene annotations, including CAZy module and PUL membership, were used to annotate the network. All analyses were performed in R (v4.4.2) using the following packages: dplyr (v1.1.4; (*36*)), tidyr (v1.3.1; (*42*)), ggplot2 (v3.5.2; (*33*)), reshape2 (v1.4.4; (*40*)), rstatix (v0.7.2; (*41*)), DESeq2 (1.46.0; (*38*)), tibble (v3.2.1; (*37*)), plotly (v4.10.4; (*39*)), and readxl (v1.4.5; (*43*)).

### Reconstruction of carbohydrate utilization pathways

The subsystem-based comparative genomic approach, implemented in the mcSEED genomic platform and database (*46*) was used to analyze the genomic and functional context of differentially expressed genes in *S. copri* among other human intestinal taxa. Some of the mcSEED reconstructed carbohydrate utilization (CU) pathways have been described in our previous studies of *Bifidobacterium, Caldicellulosiruptor* and *Thermotoga* lineages (*47–49*). For genes assigned to carbohydrate utilization pathways not previously described, we also performed protein similarity searches against major databases of curated protein annotations (Swiss-Prot, KEGG, PDB, PFam, TCDB, CAZy, RegPrecise) and published scientific articles using PaperBLAST (*50*). In the case of candidate transcription factors (TFs) we searched for their previously characterized TF orthologs in the RegPrecise database (*18*). The annotated components of the reconstructed pathways for various carbohydrates and complex polysaccharides include intracellular catabolic enzymes, periplasmic and extracellular CAZymes, surface glycan binding proteins (SGBPs), outer membrane transporters (SusCDs), and cytoplasmic transporters. mcSEED functional gene annotations are described in **Table 1** and **Supplementary Table 1**.

### Reconstruction of transcription factor regulons for carbohydrate utilization pathways

For *ab initio* prediction and reconstruction of carbohydrate utilization regulons, we employed the comparative genomics approach previously described for *de novo* inference of transcription factor binding site motifs and regulon analysis for numerous carbohydrate pathways in diverse bacterial taxa (*47, 49, 51, 52*). First, we identified genes encoding potential carbohydrate-utilzation related transcription factors by analyzing the genomic context of carbohydrate utilization pathways genes that were differentially expressed during growth on various pectins, resulting in identification of five candidate DNA-binding transcription factors from the the HTCS, LacI and NrtR protein families plus one RNA polymerase ECF-type sigma factor. These protein families are commonly implicated in carbohydrate utilization transcriptional networks in bacteria according to the RegPrecise database (*18*). Two HTCS regulators for control of arabinan/AOS and pectic galactan/GOS utilization, as well as the arabinose repressor AraR from the NrtR family and the LacI-family regulator KdgR for downstream catabolism of hexuronate are orthologous to previously described TFs from *Bacteroides* spp. (*51*).

For each candidate transcription factor in *S*.*copri* F5_2 and its orthologs in closely-related genomes from the *Segatella* genus, we analyzed their genomic context in the mcSEED database to collect training sets of potentially co-regulated carbohydrate utilization genes located in conserved genomic neighborhoods with a transcription factor gene. For identification of candidate transcription factor binding sites (TFBS), we used a phylogenetic footprinting approach (*48, 49*). Multiple alignments of upstream DNA sequences of collected orthologous were obtained using ClustalW in the mcSEED platform as previously described (*51, 52*)). After construction of a positional weight matrix (PWM) for each identified DNA motif, we searched for additional TFBSs in *S. copri* genome. WebLogo (version 3) was utilized to draw consensus sequences for derived TFBS motifs (github.com/WebLogo/weblogo/).

## Acknowledgments

This work was supported by the Novo Nordisk Foundation via grants NNF22OC0072911, NNF22OC0077058, NNF22SA0077601, NNF20SA0067193 and by NIH Grant DK30292. We thank Martin Meier for nucleic acid isolation and sequencing library preparation, Janaki Lelwala-Guruge for anaerobic microbiology expertise, Brian Koebbe and Eric Martin for computing support and members of the Genome Technology Access Center (GTAC) at Washington University School of Medicine for DNA and RNA sequencing.

## AUTHOR CONTRIBUTIONS

Conceptualization: EK, ASM, BH, JIG.

Investigation: EK, MCH, SH, YC, DAR.

Methodology: EK, MCH, JH, LP.

Resources: EK, MCH, SH, YC, JH, LP, DAR, MJB, ASM, BH, JIG.

Writing: EK, MCH, BH, JIG.

## DECLARATION OF INTERESTS

D.A.R. is a co-founder of Phenobiome, a company developing computational tools for predictive phenotype profiling of microbial communities.

## DATA AND CODE AVAILABILITY

Microbial RNA sequencing data have been deposited in the Sequencing Read Archive (SRA) under BioProject PRJNA1564762.

Code for all computational tasks and statistical analyses is available on Zenodo.

## Figures and Figure Legends

**Figure S1:**
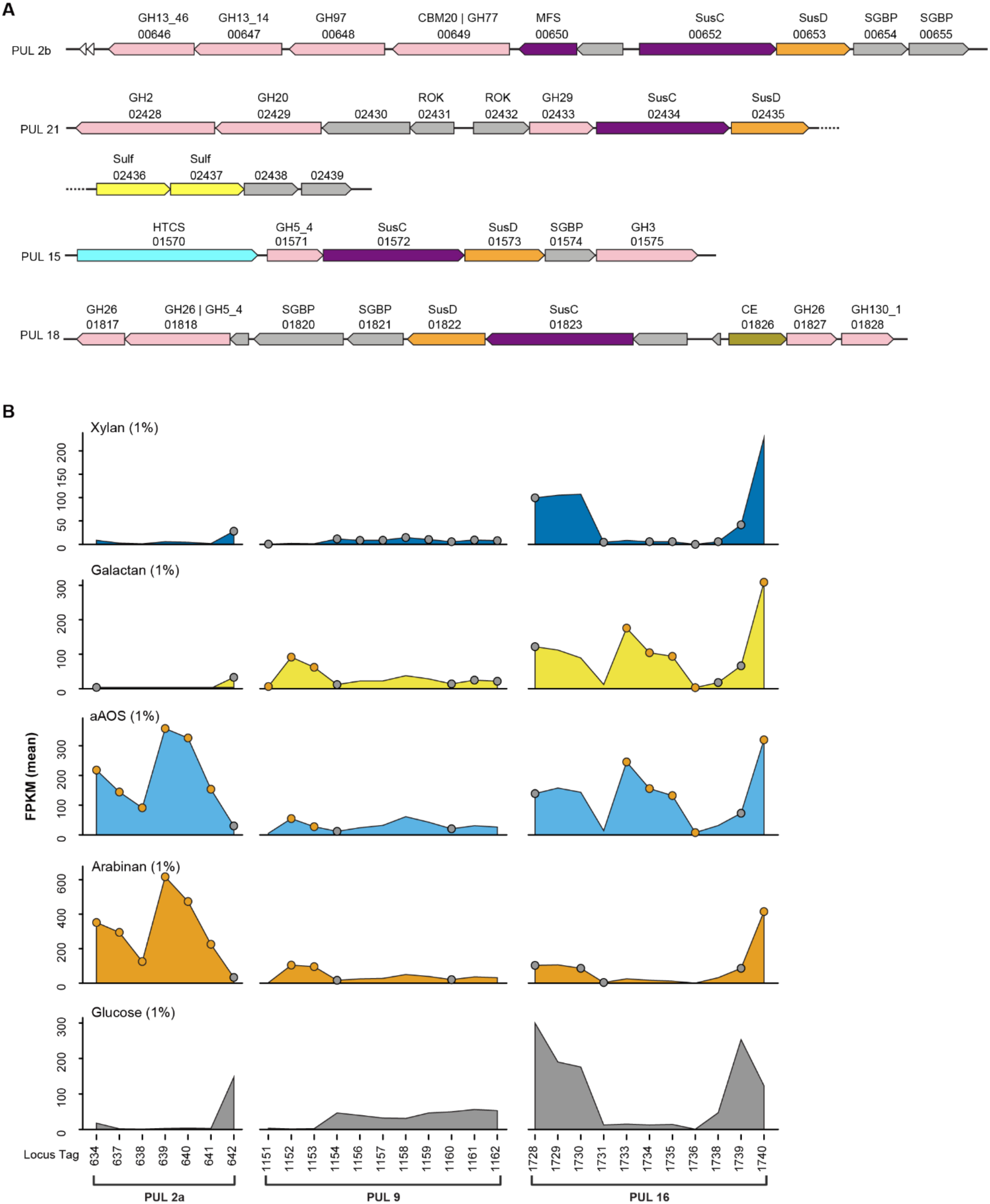
Genomic organization for additional PULs predicted to encode pectin-acting CAZymes and expression patterns induced by growth on additional substrates. (**A**) Genomic structure of PUL 2b, PUL 15, PUL 18 and PUL 21. CAZyme and associated protein families are indicated by gene colors. (**B**) Transcriptional activity (FPKM, horizontal axis) of genes (vertical axis) encoded by PUL 2a, PUL 9 and PUL 16. The six panels display transcriptional activity in cultures grown in the presence of arabinan, AOS, citrus pectin, galactan, xylan, or glucose, the reference substrate. For each gene in each PUL, the results of differential expression relative to the reference condition are indicated by the presence (q < 0.05) or absence (q ≥ 0.05) of circles and colored by the direction of their response (orange, higher expression; grey, lower expression).

